# Dendritic plasticity of rod bipolar cells during retinal degeneration

**DOI:** 10.64898/2026.12.27.776981

**Authors:** Kyle Kim, Gordon L. Fain, Alapakkam P. Sampath

## Abstract

Retinitis pigmentosa (RP) is an inherited retinal degeneration that causes blindness, yet many patients retain usable vision well into adulthood. Neurons downstream of dying photoreceptors adapt in response to the gradual loss of input, but changes in the structural and functional properties of individual cells over time remain unclear. Here, we combined patch-clamp recording and confocal imaging from rod bipolar cells (RBCs) in a mouse model of RP. RBC dendritic morphology changed early in degeneration while physiological responses were largely preserved, indicating that structural remodeling precedes functional changes. During mid-to-late stages in degeneration, some RBCs lost their input from rods and rewired to cones, a transition that appeared rapid and occurred on a cell-by-cell basis. Characterizing how RBCs adapt to the progressive loss of photoreceptor input will inform our understanding of dendritic plasticity across the central nervous system and the optimal timing of therapeutic intervention in retinal degeneration.

## Introduction

How neuronal structure and function change during degeneration is still largely unknown. Because retinal neurons are organized into well-defined circuits and their physiological responses can be measured directly with light, the retina provides a powerful model for investigating how neurons can adapt to progressive loss of synaptic input. In retinal degeneration, the death of photoreceptors initiates a process of remodeling that changes the structure and function of downstream neurons (*1*, *2*). Although the initial defects in photoreceptors have been characterized extensively, considerably less is known about how second-order and third-order neurons adapt to the loss of synaptic input across different stages of degeneration (*3–6*). We believe that understanding the remodeling process in retinal neurons can serve as an intermediary for broadly understanding how individual neurons respond to loss of input in a progressive manner throughout the rest of the central nervous system (CNS).

Retinitis pigmentosa (RP) is a group of inherited retinal disorders associated with initial rod photoreceptor loss and later cone photoreceptor loss; eventually, complete blindness occurs (*7–11*). In most forms of RP, rods disappear gradually, yet humans with RP experience relatively normal visual acuity for long periods (*7*, *9*, *10*). This observation suggests that some form of plasticity or remodeling might permit the maintenance of functional capability even as rods die. Retinal remodeling has previously been thought to be maladaptive from the formation of ectopic synapses and spontaneous oscillatory activity (*1*, *2*, *12–17*). These changes in the neural circuitry were believed to act as a barrier towards treatment options. Recent studies, using genetic models of retinal degeneration or preparations in which photoreceptors are ablated, suggest that remodeling may instead be beneficial to maintaining retinal function at least during the early stages of the disease (*18–21*). For example, the robust preservation of the b-wave in the electroretinogram (ERG), which reflects the bipolar cell activity, can occur even when the a-wave, which reflects photoreceptor activity, decreases precipitously in both ablation and disease models (*21–24*). These observations suggest that the remaining circuitry may compensate for the loss of input. Settling this debate is fundamental to understand how remodeling can drive therapies for RP.

To understand how individual neurons respond to loss of synaptic input and further our understanding of retinal remodeling, we have focused on rod bipolar cells (RBCs), the main second-order neuron in the primary rod pathway (*25–28*). In the mammalian retina, bipolar cells make up 40 percent of the neurons in the inner nuclear layer (INL), and a third of the bipolar cells are RBCs (*29*, *30*). RBCs receive glutamatergic input from between 20 and 40 rod photoreceptors (*25*, *26*, *31*); furthermore, unlike the 14 different cone bipolar cell types, there is anatomical and transcriptomic evidence for only a single class of RBC in mammals (*29*, *32*, *33*). RBCs are among the best-characterized bipolar cell type physiologically, providing a strong frame of reference with which to measure degenerative changes (*34–36*).

How RBC activity changes as these cells lose synaptic input from rod photoreceptors is presently unclear. Based on previous findings in retinal ganglion cells, we have hypothesized that there is a ‘critical period’ in which progressive outer retinal degeneration eventually produces significant changes in RBC anatomy and physiological function (*37*). To test this hypothesis, we have used the well-studied P23H rhodopsin knock-in mouse line, which degenerates progressively and closely mirrors the human disease phenotype (*38*, *39*). By combining electrophysiology and single-cell anatomical analysis, we demonstrate that morphological changes in RBC dendrites precede significant changes in physiological function. This change appears to occur when there is sufficient loss of rod photoreceptors and seems to be triggered by a local stressor related to the degenerative condition. Uncovering the mechanisms of synaptic reorganization in the retina during degeneration may help us understand other diseases of the CNS and aid in the development of therapies.

## Results

In earlier studies, changes in retinal organization during retinal degeneration have been investigated either with morphology or electrophysiology. To establish the relationship between alterations in neuronal structure and function, we developed a procedure that would allow recordings from single RBCs while also providing a detailed description of changes in their dendritic structure. Although it is common practice for patch-recorded cells to be filled with fluorescent dyes, which permit rudimentary determination of cell morphology in retinal slices, images generated in this way are typically of low quality. Instead, we adopted a method whereby individual cells in retinal slices were characterized physiologically and dialyzed with a neuronal tracer, neurobiotin; afterwards, the slice was fixed for confocal microscopy (see Materials & Methods). This procedure had the advantage that the fixed tissue could be stained for markers of cell identification and structure to permit further characterization of the recorded cell in association with other features of the tissue.

### High-resolution anatomical characterization of single-recorded RBCs

To identify how the electrophysiological function of RBCs correlates with anatomical features, we combined both patch-clamp electrophysiology and confocal imaging. In a dark-adapted retinal slice preparation, we recorded from RBCs in voltage-clamp mode (V_m_ = -60mV). RBCs can be characterized physiologically by their slow light responses and sensitivity to dim flashes of light (Figs. 1A and 1B) (*34–36*). Anatomically, RBCs can be identified by their cell bodies pushed up towards the top of the inner nuclear layer (INL), and their long axons and bulbar axon terminals terminating in the most proximal part of sublamina b of the inner plexiform layer (IPL) (Fig. 1C) (*31–33*). After cell-type confirmation and fixation, neurobiotin in the recording pipette was visualized with a confocal microscope, revealing the single recorded cell within the slice at high resolution (Fig. 1D) (*40*, *41*). Subsequently, reagents like peanut agglutinin (PNA), which labels the cone pedicles, could be used on the entire slice preparation (Fig.1D, right) (*42*). Through this method, the RBC dendrites can be more clearly visualized than with typical light microscopy, which is vitiated by diffraction from the density of tissue within the OPL. RBC dendrites are typically characterized by a primary dendrite emerging from the soma, which travels up the OPL beyond the cone pedicles and branches into individual dendritic termini (Fig. 1C) connecting to as many as 20 to 40 different rod photoreceptors in mouse (*31–33*).

**Figure 1:**
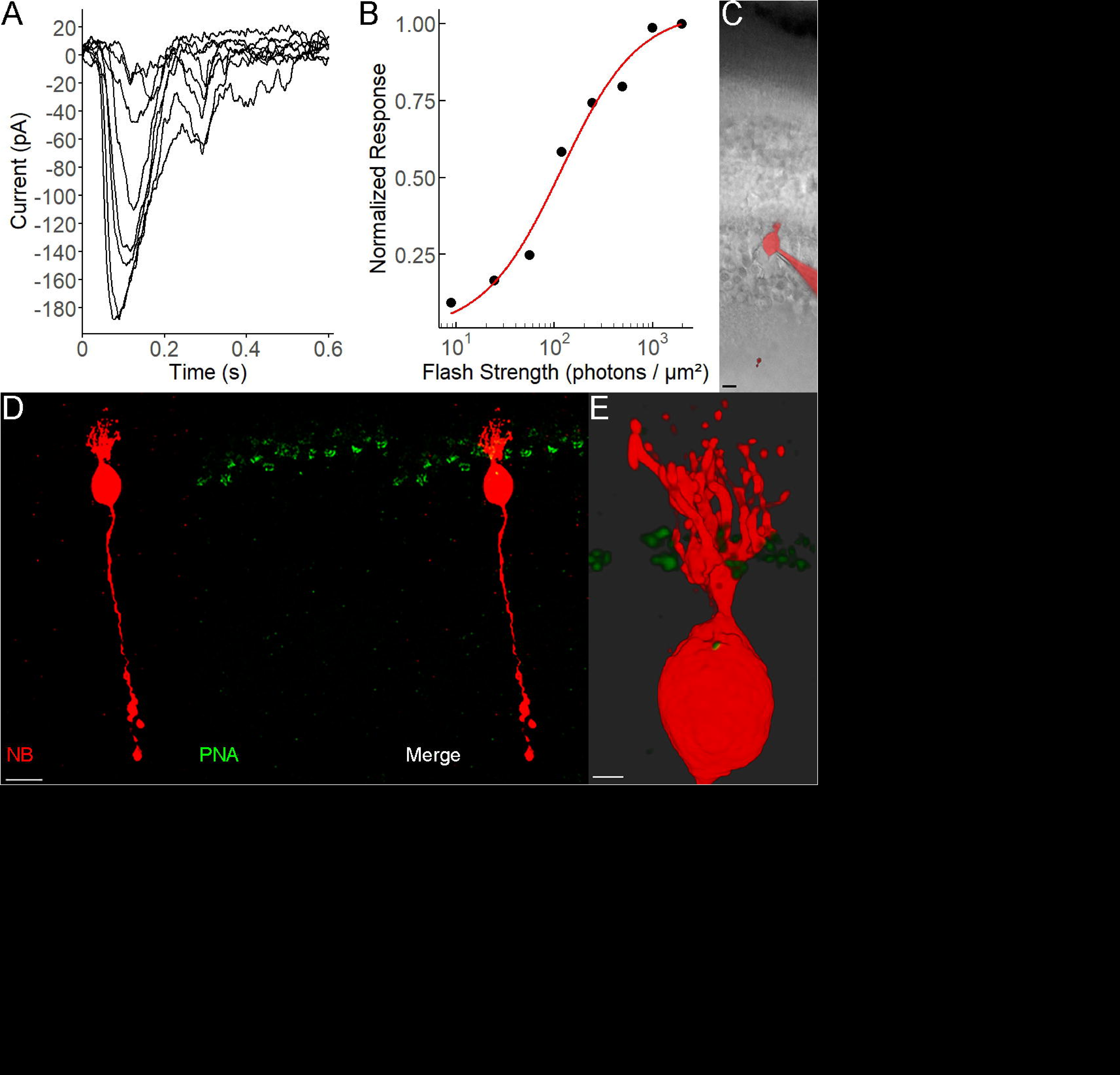
Individually recorded RBCs can be post-hoc immunolabeled for greater anatomical resolution. Representative RBC from a wild-type mouse retinal slice recorded with whole-cell patch-clamp configuration in voltage-clamp mode (V = −60 mV). (A) Photocurrents were elicited by eight 10-ms, 405-nm flashes delivering 8.8 to 2.0×10³ photons µm⁻². (B) The normalized response-intensity relationship is characteristic of rod-mediated responses. The red curve represents the Hill equation fit to the data (Eq. 1). (C) Following the recordings, the cell was visualized with fluorescent dye (red), and its position and orientation were documented using an infrared differential interference contrast image acquired at the same plane. Scale bar, 10 µm. (D) The retinal slice was subsequently fixed in paraformaldehyde, and neurobiotin (NB) introduced through the pipette internal solution was visualized with streptavidin tagged with Alexa Fluor 647 (red), using confocal microscopy. The characteristic anatomy of the RBC is evident, including a soma located within the INL, a long axon extending to the proximal edge of the IPL, and large, bulbar axon terminals. Cone pedicles were visualized with peanut agglutinin (PNA) tagged with Alexa Fluor 488 (green) and are located at the base of the OPL. Scale bar, 10 µm. (E) Three-dimensional reconstruction of the dendritic arbor using Imaris reveals the fine dendritic processes of the RBC. A primary dendrite extends from the soma through the OPL, where it branches into smaller dendritic tips that contact rod photoreceptor axon terminals. Scale bar, 2 µm.

We produced 3-D structures of recorded RBCs to visualize the spatial organization of their dendritic arborization and determine how their dendrites interact with neighboring cells within the OPL (Fig. 1E). We made in-depth anatomical measurements with Imaris software to provide volumetric measurements of the 3D-surface representation of the dendrites and cell body (Supplementary Fig. 1). We also measured the dendrites alone with the Imaris filament tracer algorithm (Supplementary Figure 1). This methodology made it possible for us to provide quantitative measurements of changes in dendritic morphology (Table 1).

**Table 1:** Anatomical analysis of traced rod bipolar cells during retinal degeneration.

|  | **WT**<br>(n = 7) | **1MO**<br>(n = 4) | **2MO**<br>(n = 6) | **3MO**<br>(n = 11) | **ANOVA**<br>*p* |
|---|---|---|---|---|---|
| Cell body and dendrite volume (µm<sup>3</sup>) | 1476.1 ± 452.1 | 517.4 ± 87.3<sup>**</sup> | 916.1 ± 135.9<sup>††</sup> | 1231.3 ± 304.1<sup>†††‡</sup> | < 0.001 |
| Cell body diameter (µm) | 7.8 ± 0.6 | 7.6 ± 1.3 | 8.1 ± 0.5 | 8.1 ± 0.6 | 0.689 |
| Total dendritic length (µm) | 129.0 ± 58.0 | 46.2 ± 14.2<sup>*</sup> | 54.2 ± 24.9 | 72.4 ± 36.5 | 0.024 |
| Total dendritic surface area (µm<sup>2</sup>) | 252.6 ± 94.6 | 96.2 ± 41.3<sup>*</sup> | 105.6 ± 54.4<sup>*</sup> | 144.0 ± 68.1 | 0.022 |
| Total dendritic filament volume (µm<sup>3</sup>) | 42.3 ± 14.3 | 17.3 ± 11.1<sup>*</sup> | 16.9 ± 9.7<sup>*</sup> | 24.2 ± 11.2 | 0.026 |
| Branch points | 23.9 ± 15.3 | 7.8 ± 3.5 | 6.8 ± 4.1 | 11.5 ± 8.9 | 0.082 |
| Terminal tips | 21.9 ± 10.3 | 11.5 ± 4.2 | 10.7 ± 4.7 | 13.9 ± 6.8 | 0.146 |

*Note.* Values are mean ± SD; n = number of cells per group. Groups were compared using Welch’s one-way ANOVA (*p* values shown) followed by Games-Howell post hoc tests. <sup>\*</sup>*p* < 0.05, <sup>\*\*</sup>*p* < 0.01 vs. WT; <sup>††</sup>*p* < 0.01, <sup>†††</sup>*p* < 0.001 vs. 1MO; <sup>‡</sup>*p* < 0.05 vs. 2MO.

### Alterations in dendritic arborization of RBCs during retinal degeneration: 1 month of age

Because RBCs in the mammalian retina are the primary recipient of rod photoreceptor output, we assessed how their responses and structure were altered during different stages of degeneration. For these experiments, we used the well-studied P23H rhodopsin knock-in mouse line (*38*). This mutation is a proline-to-histidine substitution at codon 23 of the rhodopsin gene and is the most common form of autosomal dominant RP in the United States (*7*, *9*, *10*, *43*). Because the homozygous mutation (Rho^P23H/P23H^) results in an aggressive retinal degeneration phenotype, we used slowly degenerating P23H heterozygous mice (Rho^P23H/+^) for all parts of this study, hereafter denoted simply as P23H mice. Previous work using ERGs has shown that dim-flash sensitivity in the P23H retina is relatively intact until 5 months of age; as a result, we chose 1-month, 2-month, and 3-month-old mice in our study to capture the stages in which functional downstream changes occur (*24*, *38*, *44*). The earliest tested age point was 1 month, when the retina has fully matured (*45*); at this age, P23H mice undergo rapid retinal degeneration and significant changes in the number of outer nuclear layer (ONL) nuclei, ONL thickness, and outer-segment length (*38*, *46*). These trends continue, albeit slowly, in 2-month and 3-month-old P23H mice. By 3 months, the ONL thickness in these mice is approximately a third of that of wild-type retinas.

At 1 month of age, RBCs from P23H retinas exhibited relatively preserved physiological function compared with WT controls, with light-evoked responses remaining well within the dim-light regime (Fig. 2A). Despite this preserved physiological function, RBCs from P23H retinas exhibited anatomical alterations even at this early stage. RBCs from 1-month-old P23H retinas retained their characteristic long axon and bulbar axon terminals in the IPL; however, the distinct primary dendrite in the OPL observed in WT RBCs was no longer apparent (Fig. 2C). Instead, the primary dendrite appeared to have retracted into the cell body, where instead multiple dendrites emerged and extended into the OPL with their terminals positioned closer to the cone pedicles than in WT RBCs (Fig. 2D).

**Figure 2:**
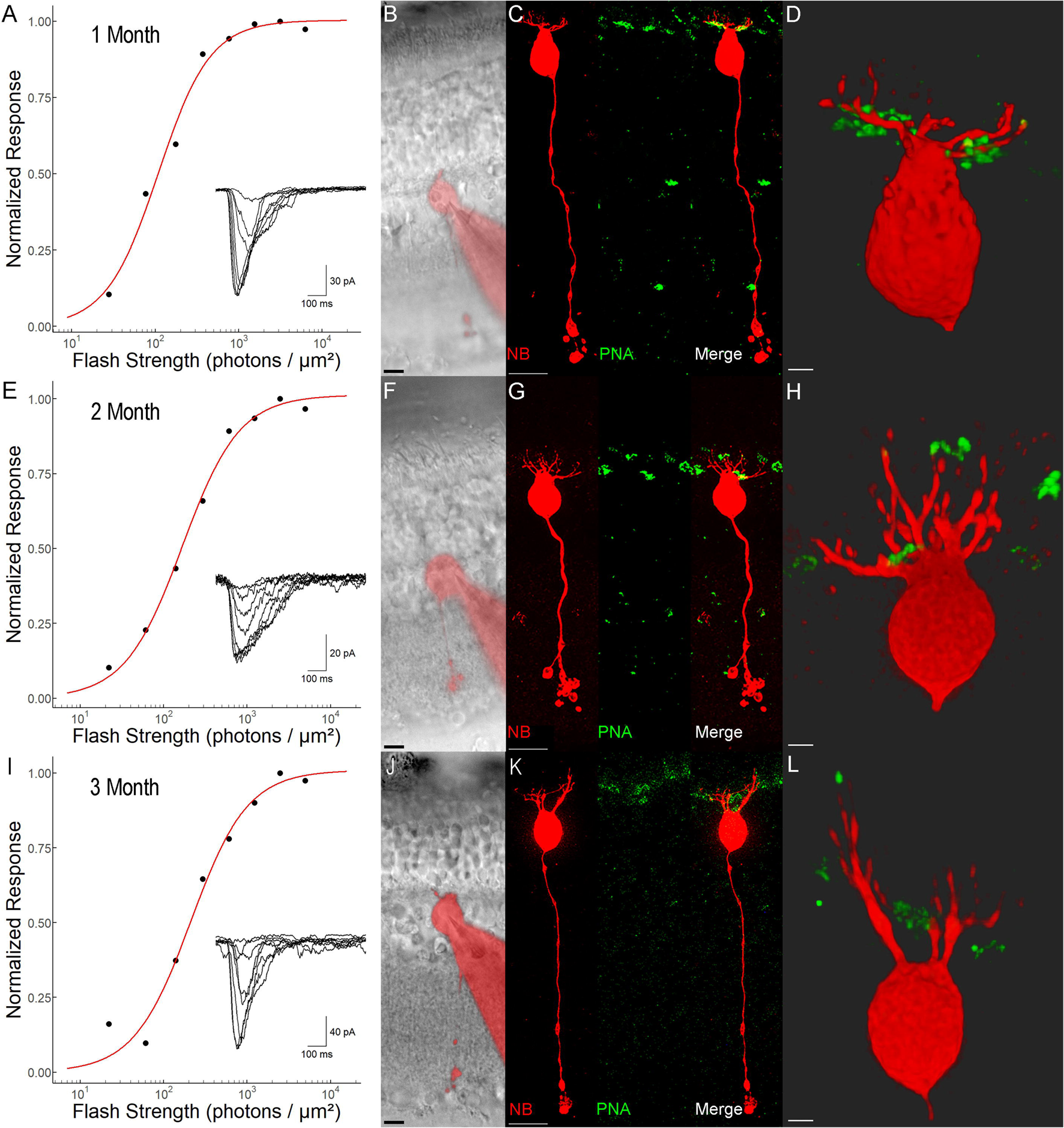
RBCs in the P23H retina show changes in dendritic anatomy but retain dim light sensitivity. Representative RBCs from 1-month, 2-month, and 3-month-old P23H heterozygous mice with rod-mediated responses. All photocurrents were elicited by eight 10-ms, 405-nm flashes delivering 2.8×10¹ to 6.3×10³ photons µm⁻². (A) A representative RBC from a 1-month-old P23H heterozygous mouse exhibits rod-mediated light sensitivity consistent with that of wild-type RBCs. (B-D) The cell body is appropriately positioned within the INL, and the axon and axon terminals retain their characteristic RBC morphology; however, the dendritic arbor is substantially retracted, and a distinct primary dendrite is no longer apparent. (E) A representative RBC from a 2-month-old P23H heterozygous mouse exhibits rod-mediated light sensitivity similar to that observed in wild-type RBCs. (F-H) The cell body, axon, and axon terminals retain characteristic RBC morphology, whereas the dendritic arbor extends toward the OPL and exhibits multiple dendritic appendages. (I) A representative RBC from a 3-month-old P23H heterozygous mouse also exhibits rod-mediated light sensitivity. (J-L) The cell body, axon, and axon terminals retain characteristic RBC morphology, while the dendritic arbor, similar to that observed at 2 months, extends into the OPL and contains multiple dendritic appendages. Scale bars, 10 µm (B, C, F, G, J, K) and 2 µm (D, H, L). PNA, peanut agglutinin; NB, Neurobiotin (C, G, K).

These changes in dendritic architecture were accompanied by significant differences in cell volume compared with WT controls (p < 0.01; Fig. 2D, Table 1). RBCs from 1-month-old P23H retinas also exhibited reduced total dendritic length (p < 0.05; Table 1). This reduction in dendritic extent is consistent with early dendritic remodeling or retraction following photoreceptor degeneration. Importantly, soma diameter remained comparable to WT controls (Table 1), suggesting that the observed changes in cell volume were primarily associated with alterations in dendritic architecture rather than changes in soma size.

### RBCs in P23H mice 2 and 3 months of age

In mice 2 and 3 months of age, RBCs from P23H retinas continued to exhibit light-evoked responses at dim light intensities (Figs. 2E and 2I), with physiological response properties remaining comparable to those of WT and 1-month-old P23H RBCs. The characteristic long axon and bulbar axon terminals were also retained at both ages (Figs. 2F and 2J). In contrast to the reduced dendritic extent observed at 1 month, at 2 and 3 months the dendrites of RBCs in P23H mice extended substantially further into the OPL, well past the level of the cone pedicles resembling RBCs in WT mice. These dendrites continued to emerge directly from the cell body rather than from a distinct primary dendrite (Figs. 2F and 2J). Consistent with the increased dendritic arbors, RBCs from these retinas exhibited dendritic measurements comparable to WT controls (Table 1). Together, these findings indicate that RBC anatomy undergoes significant remodeling during the early stages of P23H-mediated retinal degeneration, characterized by an initial reduction and subsequent recovery of dendritic volume, likely in response to the rapid rod degeneration observed in these mice. The persistence of a relatively preserved physiological response despite early structural alteration indicates that anatomical remodeling of RBCs occurs before substantial alteration of physiological function.

### Mid-to-late-stage retinal degeneration: rewiring of RBCs to cones

Previous studies have indicated that RBCs in the *Rh^-/-^* mouse retina lacking the rhodopsin gene can form anatomical contacts with cones (*47*); we have recently shown that these contacts are physiologically significant (*23*). As a result, we were curious whether cone-driven RBCs may also be seen in P23H mice, where rod function remains but rod photoreceptor death is progressing.

In RBCs from P23H mice, we observed light-evoked responses at stimulus intensities well within the cone-mediated regime in animals as early as 2 months of age (Fig. 3A), similar to those previously observed in *Rh^-/-^* mice (*23*). Regardless of physiological response properties, all RBCs retained their characteristic soma location, axon, and axon terminals (Fig. 3B). In contrast to the dendritic arborization observed in rod-sensitive P23H RBCs, cone-sensitive RBCs from P23H mice 2 and 3 months of age had dendrites that projected more laterally and generally lacked the fine terminal tips observed in rod connections (Fig. 3C). This distinct dendritic morphology may reflect differences in the size and position of rod spherules, which are smaller than cone pedicles and are positioned more distally within the OPL(*48*). Consistent with this possibility, co-labeling with PNA and tertiary labeling with a major component of ribbon synapses, CTBP2 (C-terminal binding protein 2), revealed that the dendritic terminations of cone-sensitive RBCs were positioned in close proximity to the cone pedicles, and these connections seem to recruit, at least in part, some presynaptic machinery (Figs. 3D and 3E) (*49*, *50*). Though these connections were functional and within distance for neurotransmitter release, they did not seem to be invaginating synapses (*51–53*). Furthermore, cone-mediated RBCs displayed dendrites that branched throughout the OPL, with some dendrites apparently making connections with rod photoreceptor terminals, as indicated by the characteristic horseshoe-shaped ribbon synapses and absence of PNA colocalization (Fig. 3F). The lack of dim-light sensitivity suggests that the dendritic connections of RBCs may be indiscriminate and may wire to dysfunctional or unhealthy rods.

**Figure 3:**
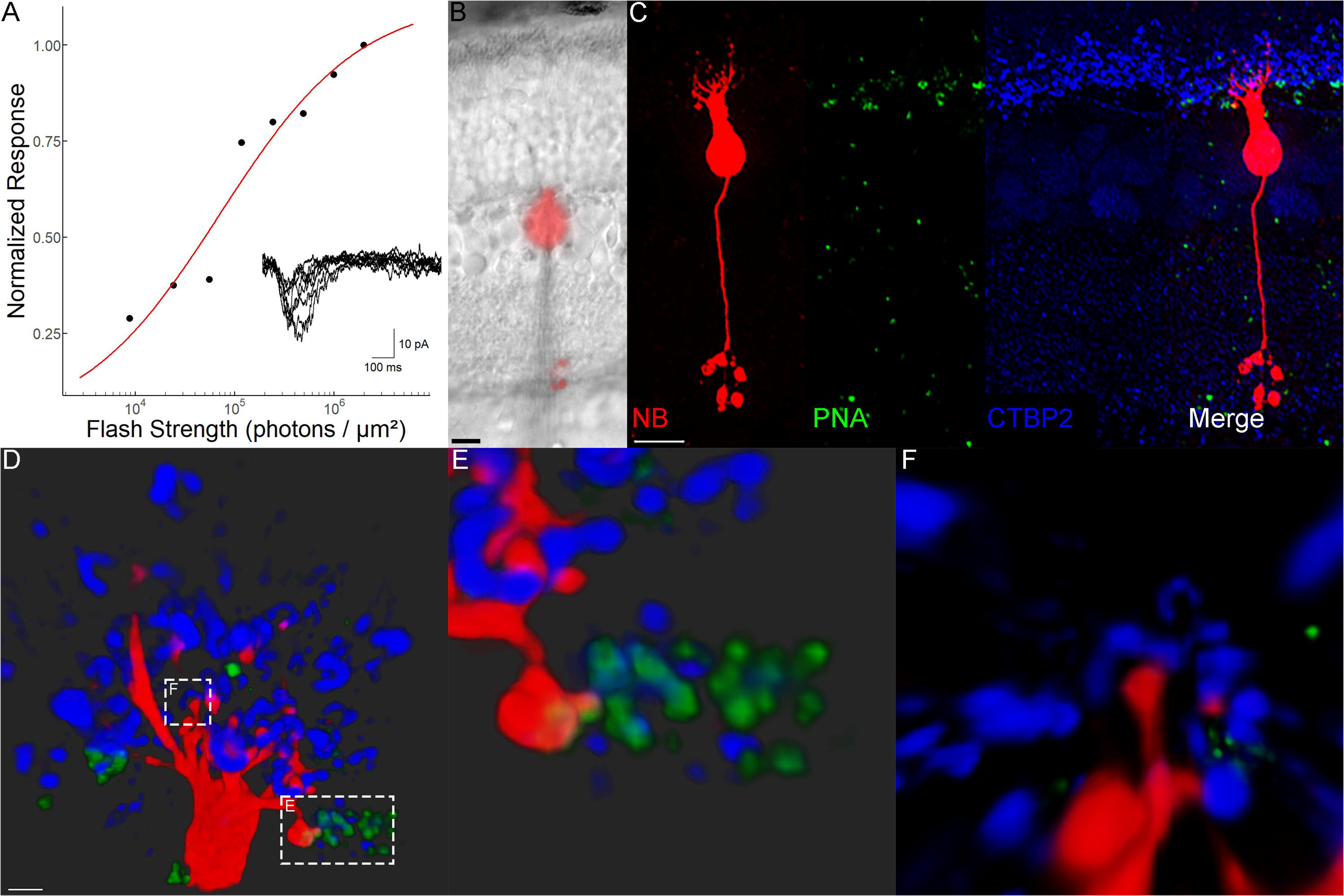
RBCs in the P23H retina can show cone-mediated light sensitivity. Representative RBC from a 3-month-old P23H heterozygous mouse with cone-mediated responses. (A) Current responses were elicited by eight 10-ms, 405-nm flashes delivering 2.0×10 to 4.4×10 photons µm⁻². Normalized response-intensity relations for the responses suggest a cone-mediated response. (B) Immediately following the recordings, the cell was visualized with fluorescent dye (red) and confirmed as an RBC based on its cell body, axon, and axon terminals. Scale bar, 10 µm. (C) Higher resolution imaging with a confocal microscope shows altered dendritic arborization and RBC anatomy (red). Co-labeling with PNA (peanut agglutinin) and CTBP2 (C-terminal-binding protein 2) reveals the cone pedicles and synapses, respectively. Scale bar, 10 µm. NB, Neurobiotin. (D) A 3D reconstruction of the z-stack in (C) reveals where dendrites terminate spatially, localizing closely with the cone pedicles. Scale bar, 2 µm. (E) A magnified image of a dendritic projection closely co-localized with PNA. Notably, there appears to be CTBP2 punctate surrounding the region, but no recognizable ribbon synapse. (F) A magnified image of a dendritic projection closely co-localized with a ribbon structure without any PNA suggests that these cells still make connections with rod photoreceptor cells despite no synaptic input from them

In Fig. 4, we summarize all the sensitivity measurements made from RBCs recorded in the retinas of P23H mice. We fit the relationship between light intensity and response amplitude with the Hill equation (Materials & Methods, Eqn. 1). The RBCs from 2-month and 3-month-old P23H retinas exhibited a small, significant reduction in light sensitivity, as measured by the I_50_ value compared with wild-type controls (Figs. 4A and 4B). This modest desensitization is consistent with the shortening of photoreceptor outer segments associated with the P23H mutation (*38*, *39*), which reduces the effective-photon collecting area of the rod outer segment. In contrast, the subset of RBCs exhibiting cone-mediated responses displayed a much larger shift in light sensitivity, with the half-maximal response occurring at photon intensities approximately 3 orders of magnitude higher than those of rod-mediated responses, corresponding to an approximately 1,000-fold increase in the flash strength required to elicit a half-maximal response (Figs. 4A and 4B). Consistent with their cone-sensitivity, responses like those in Fig. 3 also exhibited significantly speeded time-to-peaks, with the low-amplitude cone-mediated responses displaying times-to-peak faster than rod-mediated responses by about 50 ms (Fig. 4C).

**Figure 4:**
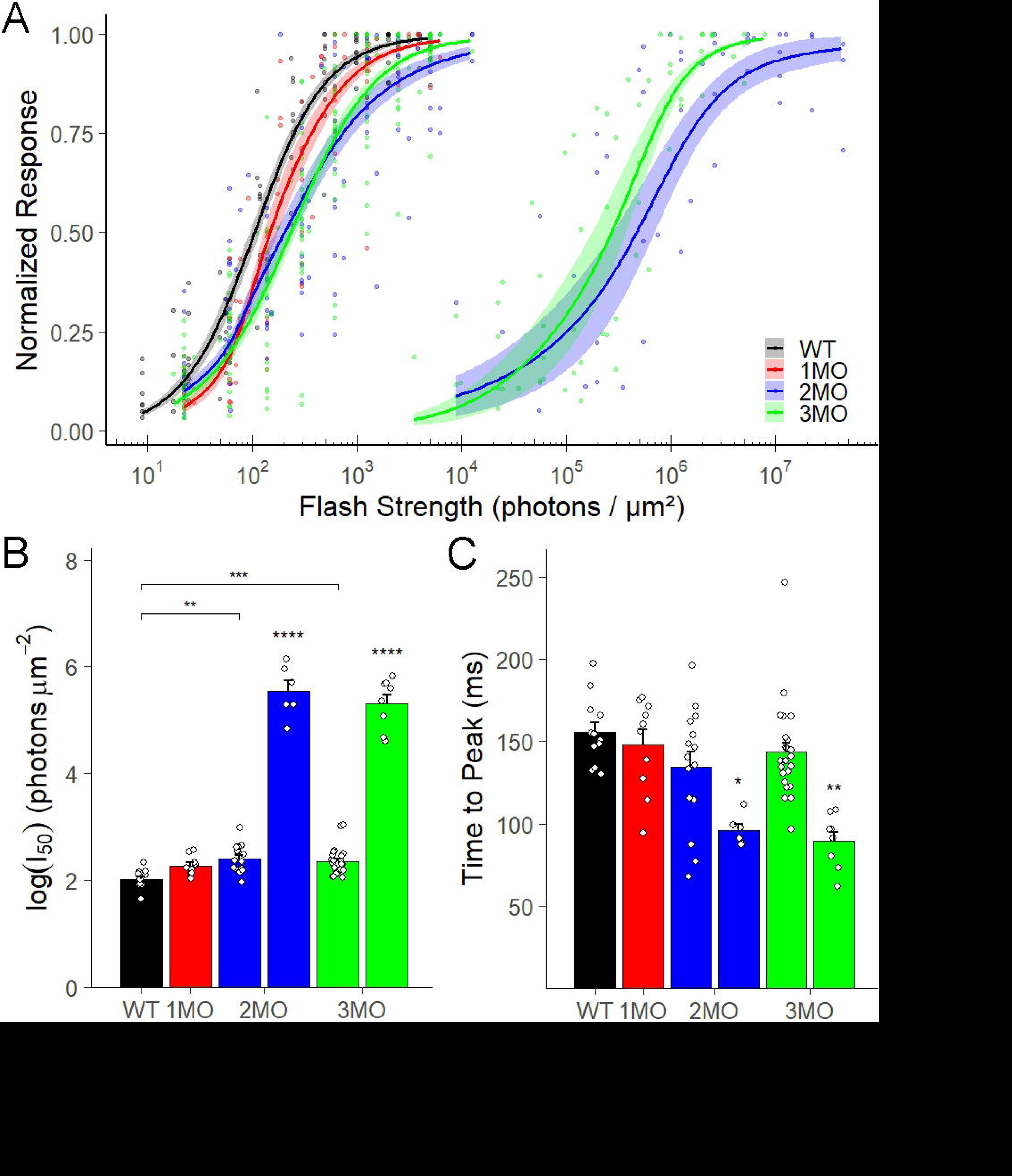
A sub-population of RBCs in the P23H retina distinctly show cone-mediated light sensitivity and response properties. (A) RBCs from 1-, 2-, and 3-month-old P23H mice (n = 13, 22, and 33, respectively) and wild-type mice (n = 13) were fit using Hill equation (Eqn. 1). Solid lines show the mean of the individual fits for each group, and shaded regions show ± SEM across cells. RBCs from wild-type retinas had a collective I_50_ value of ∼110 photons µm⁻². RBCs from 1-month old P23H retinas had a collective I_50_ value of ∼160 photons µm⁻². RBCs from 2-month-old P23H retinas showed either rod-driven (n=16) or cone-driven (n=6) light sensitivity and had collective I_50_ values of ∼210 and ∼250,000 photons µm⁻², respectively. RBCs from 3-month-old P23H retinas also showed either rod-driven (n=24) or cone-driven (n=9) light sensitivity and had collective I_50_ values of ∼220 and ∼210,000 photons µm⁻², respectively. (B) Individual I_50_ values of RBCs from 1-month, 2-month, and 3-month P23H retinas and RBCs from wild-type retinas were compiled and organized into bar graphs. The subset of cone-sensitive RBCs from 2-month and 3-month-old P23H retinas had significantly higher I_50_ values than all rod-sensitive datasets. The significant desensitization of rod-driven RBC responses in P23H retinas at 2 and 3 months relative to wildtype controls is likely due to the change in the collecting area from the P23H mutation. Asterisks without brackets indicate that the group differed significantly from all other dim groups; the asterisks reflect the largest p-value among these comparisons (**p < 0.01, ***p < 0.001, ****p < 0.0001). (C) Time-to-peak values were calculated from low-amplitude responses ranging from 20 to 60% of the max amplitude response and organized into bar graphs. The cone-sensitive RBCs from 2-month and 3-month-old P23H retinas also displayed significantly lower time-to-peak values, further suggesting a cone-mediated response (*p < 0.05, **p < 0.01).

Given that rod photoreceptors remained present at all ages examined, though progressively reduced in number, we asked whether cone-sensitive RBCs could exhibit mixed responses retaining some functional rod input. All recorded cells were stimulated with flashes spanning a broad range of light intensities, from 20 to 2,000,000 photons/µm², so that we could probe both rod-dominated and cone-dominated light regimes at their respective signaling thresholds (Figs. 5A—5C). In Fig. 5, we show the sole example of an RBC exhibiting both rod and cone components. At rod-mediated light intensities, this RBC exhibited a small, slow response consistent with minor rod input; however, at about 20,000 photons/µm², a robust and rapid cone-mediated component emerged (Fig. 5B). The resulting response-intensity relationship (Fig. 5D) was fitted with a two-component saturating exponential model (Materials & Methods, Eqn. 2). This RBC could respond across approximately 6 log units of light intensity; furthermore, the response had two levels of saturation (95% maximum) at about 60 and 100,000 photons/µm², which is consistent with a combined rod and cone sensitivity (Fig. 5D). We confirmed that the recorded cell possessed the characteristic soma, axon, and axon terminals of an RBC (Fig. 5E). Given this unusual physiological response, we additionally immunolabeled the recorded cell for protein kinase C (PKC), a canonical molecular marker of RBCs, and confirmed colocalization with the recorded cell (Figs. 5F) (*54*, *55*). These anatomical and molecular findings confirm the RBC identity and demonstrate that cone-responsive RBCs retain PKC expression.

**Figure 5:**
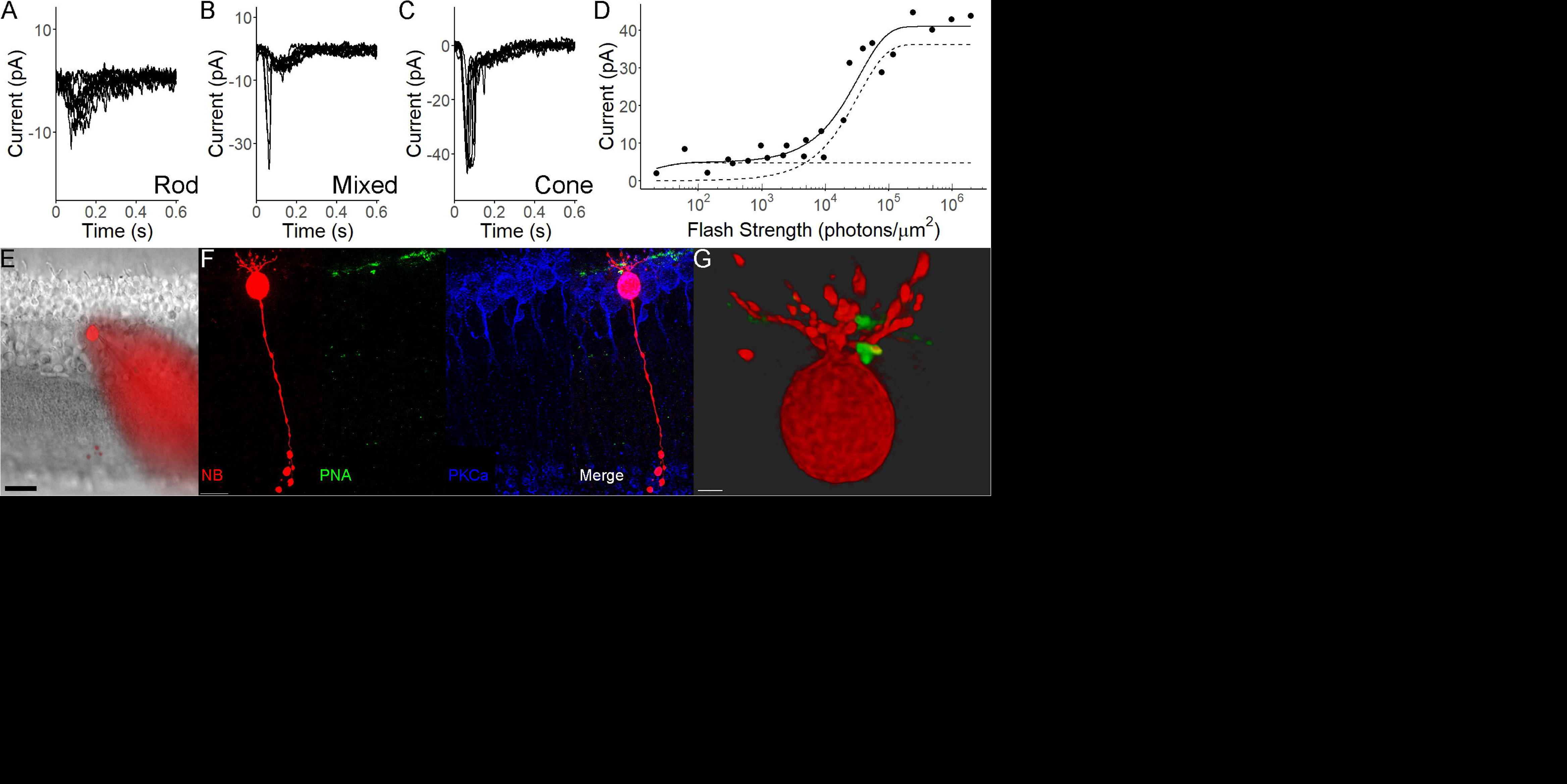
RBCs in the P23H retina may rarely receive input from both photoreceptor types. A single RBC from a 3-month-old P23H heterozygous mouse retinal slice using whole-cell patch configuration in voltage-clamp showing both rod and cone-driven responses. (A) To probe for rod input, current responses were elicited by 8 10-ms, 405-nm flashes delivering 2.0×10¹ to 5.0×10^3^ photons µm⁻². (B) To probe for the start of cone input, current responses were elicited by 8 10-ms, 405-nm flashes delivering 3.5×10^2^ to 7.9×10^4^ photons µm⁻². (C) To observe saturation of the cone input, current responses were elicited by 8 10-ms, 405-nm flashes delivering 8.8×10^3^ to 2.0×10^6^ photons µm⁻². (D) The response-intensity relations for the responses indicate that this cell responds to a wide range of light intensities, spanning 6 log units, and saturates at two different light regimes. (E) Following the recordings, the cell was imaged using a fluorescent dye (red) and confirmed as an RBC based on its cell body, axon, and axon terminals. Scale bar, 10 µm. (F) Higher resolution imaging with a confocal microscope shows that the dendritic arbors share similarities with both cone-sensitive RBCs (lateral branching) and rod-sensitive RBCs (presence of small dendritic tips). Peanut agglutinin (PNA) tagged to Alexa 488 allowed the visualization of the cone pedicles (green). Protein kinase C (PKCa) with a secondary antibody to Alexa 568 was used to molecularly characterize the cell type as an RBC (blue). Scale bar, 10 µm. NB, Neurobiotin. (G) A 3D reconstruction of the cell body and dendrites further show that this cell not only retains similarities to both cone-sensitive and rod-sensitive RBCs but also colocalizes with the cone pedicles. Scale bar, 2 µm.

Examination of the dendritic arbor further revealed intermediate features between the cone-sensitive and rod-sensitive RBCs. This RBC not only possessed lateral dendritic arbors resembling those of cone-sensitive RBCs but also retained small dendritic tips characteristic of rod-sensitive RBCs (Fig. 5G). While rare, this finding provides evidence for a transitional state of RBC rewiring in the P23H retina, in which individual RBCs can retain a small detectable rod input while acquiring a robust cone-mediated response. The apparent rarity of this phenotype (observed once among 56 RBCs at either 2 months or 3 months) suggests however that this mixed-input state may represent a brief, transient stage in the remodeling process.

### Rewiring of RBC dendrites occurs locally on a cell-by-cell basis

Previous studies have shown that the rate and severity of retinal degeneration in P23H mice can vary significantly as a function of sex and retinal region (*38*, *56*). To minimize these sources of variability, we used equal numbers of male and female mice and restricted our recordings to the dorsal half of the retina. Because individual cells could not be precisely localized within the retinal slice, we could not determine the exact position of each RBC relative to the optic nerve. As a result, we could not determine whether rewiring was associated with regional differences in degeneration or cone photoreceptor distribution along the dorsal-ventral retinal axis. Some insight into the spatial relationship between rod-dominated and cone-dominated RBCs emerged, however, from the observation of a pair of RBCs located less than 20 µm apart (Figs. 6A and 6B). An RBC with rod-sensitivity (left) and an RBC with cone-sensitivity (right) had quite different dendritic morphologies despite their proximity. 3D reconstruction further revealed that the rod-sensitive RBC retained small dendritic tips characteristic of rod input (Fig; 6C), whereas the cone-sensitive RBC had laterally spanned dendritic arbors closely associated with cone pedicles (Fig. 6D). Thus, even within a highly localized region of the retina, neighboring RBCs can exhibit distinct patterns of dendritic remodeling and photoreceptor sensitivity. This finding argues against broad regional differences as the source of RBC rewiring and instead suggests that rewiring may be determined by the local environment and extent of rod loss.

**Figure 6:**
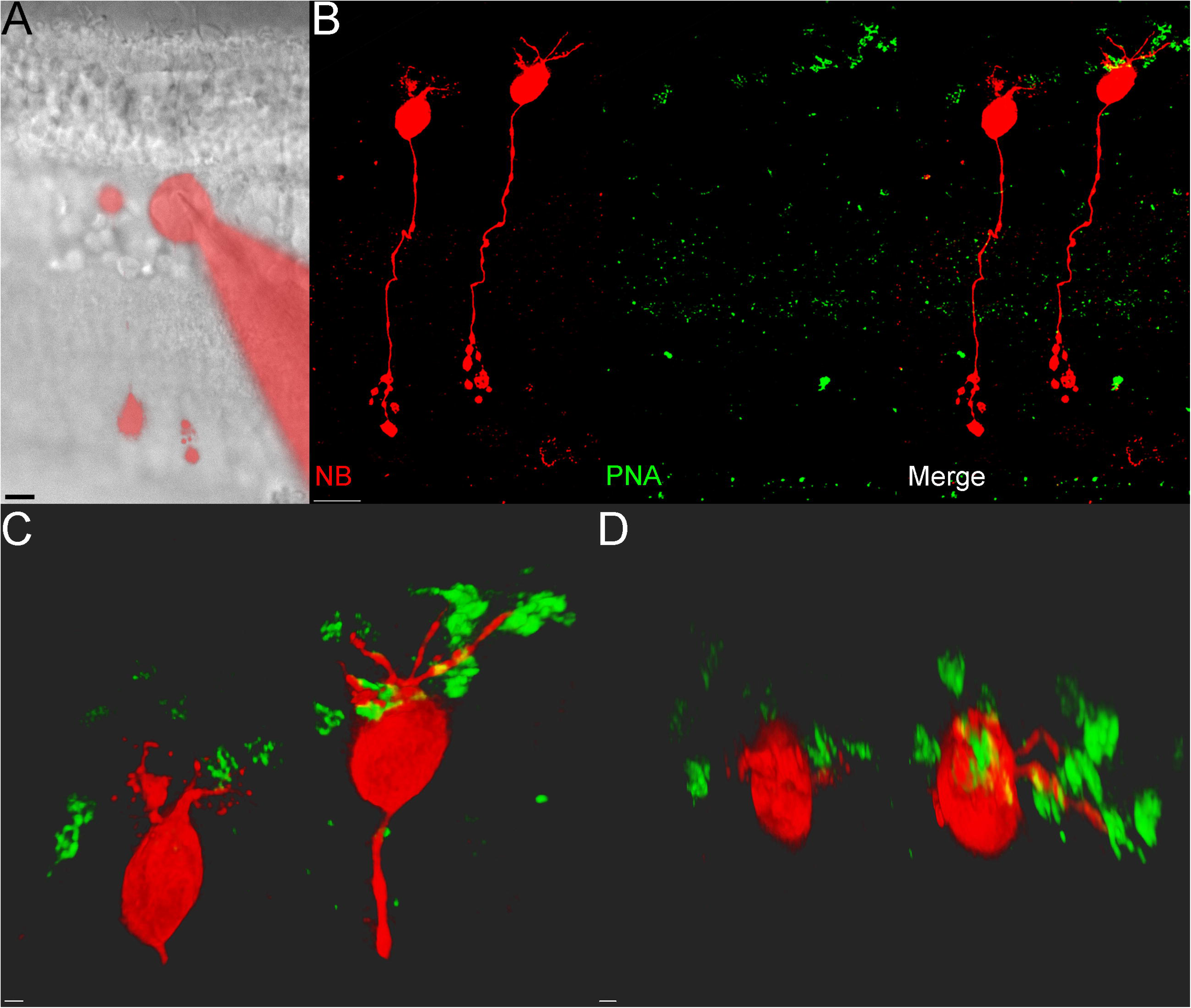
RBCs rewire on a cell-by-cell basis. Representative pair of RBCs from a 2-month-old P23H heterozygous mouse approximately 20 micrometers apart. (A) In the slice, an RBC with rod-driven activity (left) and an RBC cone-driven activity (right) were recorded. Scale bar, 10 µm. (B) Visualization of these cells with Neurobiotin (NB) and confocal microscopy show distinct dendritic anatomy between the two cells although other anatomical hallmarks of RBCs remain. Scale bar, 10 µm. PNA, peanut agglutinin. (C) A horizontal view of the two RBCs shows that the rod-driven RBC display no clear colocalization with the cone pedicles (as indicated by PNA). Scale bar, 2 µm. (D) In contrast, a vertical view of the two RBCs shows that the cone-driven RBC displays clear colocalization with PNA. Scale bar, 2 µm.

## Discussion

Through a combination of physiological characterization and immunolabeling of RBCs to determine their detailed dendritic morphology, we found clear changes in dendritic structure in P23H mice during the early stages of retinal degeneration and prior to alterations in their physiological properties. As rod photoreceptor cell death progresses, we found that some RBCs rewire to cones and acquire cone-mediated light sensitivity. Furthermore, the transition from rod-mediated to cone-mediated responses appears to be rapid, and rewiring seems to depend on the local microenvironment of individual RBCs instead of, or in addition to gross regional differences within the retina. Altogether, these findings suggest that RBCs undergo initial anatomical remodeling that may preserve physiological function during retinal degeneration, while progressive rod photoreceptor loss eventually leads to functional changes in RBC sensitivity.

### Bipolar cell rewiring throughout the retinal circuitry

The plasticity of bipolar cell dendrites has been appreciated in previous studies of retinal degeneration. As rod photoreceptors die, rod bipolar dendrites sprout and frequently extend into the outer nuclear layer presumably looking for glutamatergic input (*3*, *5*, *12*, *13*, *47*). This plasticity does not appear to occur in retinas from mice that are *Gnat1^-/-^* (G protein subunit alpha transducin 1) or *ELFN1^-/-^* (extracellular leucine rich repeat and fibronectin type III domain containing 1), excluding the possibility that the loss of synaptic signaling or the loss of phototransduction is sufficient by itself to induce RBC rewiring (*23*). It is likely that the degeneration of rod photoreceptors, which occurs rapidly in rhodopsin knockout mice, is somehow responsible. This notion is supported by previous work from other groups. Studies using targeted photoreceptor ablation have shown that partial cone loss can trigger synapse remodeling, while deafferentation of adult RBCs can promote the formation of new synapses with surviving photoreceptors (*18*, *19*, *21*). While these studies use more directed ablation, they also show that circuits can reorganizing their synaptic connectivity in response to local changes in photoreceptor input, even after development.

We now show in a more gradual model of retinal degeneration that RBC rewiring occurs even in the continued presence of rod signaling. Our data suggest that local differences in synaptic connectivity, photoreceptor survival, or some other aspects of the surrounding retinal microenvironment may influence the extent to which individual RBCs can rewire. At present, it is unknown whether this association is causal. Future experiments that directly manipulate the mechanisms underlying dendritic remodeling will be necessary to determine whether these structural changes are required for maintaining physiological function. One candidate cell type is the retinal Müller glia cell, which can hypertrophy and attempt to encapsulate the site of damage during retinal degeneration (*1*, *2*). In addition, microglia have been shown to phagocytose unhealthy photoreceptors during degeneration (*57*, *58*). Other studies have shown that retinoic-acid signaling, which increases in the degenerating retina, drives pathological remodeling of inner retinal neurons in regions of local photoreceptor loss and promotes neurite outgrowth (*16*, *58*, *59*). The extent to which this process influences RBC dendrites is not known. Defining the mechanism of RBC rewiring will be important for determining whether RBC remodeling is at least in part the basis for the relatively prolonged visual function observed in humans with retinal degenerative diseases such as retinitis pigmentosa (*7*, *10*).

While our study provides a detailed characterization of how individual RBCs respond to retinal degeneration, the proportion of RBCs that undergo rewiring and the rate of this process within the retinal circuitry remain uncertain. ERG recordings from P23H mice at similar ages have demonstrated enhancement of the scotopic or rod-driven b-wave, which must result from greater photoreceptor-to-bipolar cell connectivity in the outer retina (*24*, *60*, *61*). It remains unclear whether RBC rewiring accounts for a substantial proportion of this adaptive response (*21–24*). We believe that RBCs are likely to contribute substantially to this effect because they comprise approximately one-third of bipolar cells in the mouse retina (*29*, *30*), while cone bipolar and horizontal cells appear to maintain responsiveness although with lower sensitivity (*6*). The dendritic growth we have observed (Table 1) may support new connections to rods as well as to cones and may contribute to the maintenance of the scotopic b-wave. Larger-scale approaches, such as GCaMP-based calcium imaging, may provide the resolution necessary to determine how rapidly individual RBCs transition between photoreceptor inputs and whether this transition represents a broader feature of retinal degeneration.

### The role of bipolar cell rewiring in the therapeutics of retinal degeneration

Understanding how surviving retinal neurons adapt to photoreceptor degeneration has important implications for emerging therapeutic strategies for retinitis pigmentosa and age-related macular degeneration. Multiple approaches, including gene therapy and retinal prostheses, seek to restore visual signaling despite the loss of photoreceptors. These two approaches sit on opposite sides of the spectrum with regard to disease progression, with gene therapy most useful for early-stage disease and protheses for later stages (*1*, *2*, *62–65*). The effectiveness of these approaches depends not only on restoring or replacing the primary site of degeneration, but also on the functional state of downstream retinal circuitry.

Our finding that RBCs can undergo substantial anatomical remodeling while maintaining physiological responses suggests that downstream neurons may retain functional capacity during a significant part of the degenerative process. It is, however, unclear whether this process is reversible. Previous studies on gene therapy have suggested a critical point after which recovery is unlikely (*37*, *66*). For retinal prostheses, and in particular those subretinal protheses that directly stimulate the INL, it remains unclear how the extent of remodeling of bipolar cell dendrites affects the signals received from these devices (*65*). Defining the mechanisms that allow individual RBCs to preserve retinal function, as well as the conditions in which this compensation fails, may provide important insight into the therapeutic potential and timing of interventions for retinal degeneration.

The distinction between anatomical remodeling and physiological function observed in RBCs may represent a general principle of neuronal adaptation to changes in synaptic input. Throughout the CNS, neurons can modify their structure and synaptic properties to maintain functional output in response to altered network activity (*67*, *68*). This alteration is most apparent in dendritic spines, which represent the majority of excitatory glutamatergic synapses in the mammalian forebrain; and in long-term potentiation, which is associated with increases in dendritic spine volume and AMPA-type glutamate receptor 66trafficking to the postsynaptic membrane (*67–69*). The physiological changes of long-term potentiation (or depression) precede any gross anatomical changes. In Alzheimer’s disease, on the other hand, there is dendritic spine loss and thinning of spine morphology which can precede any noticeable changes in cognitive function (*69–71*). These observations illustrate how changes in neuronal structure can accompany alterations in synaptic function and contribute to neurological dysfunction.

Currently, it is unknown if RBCs are rewiring before any noticeable deficits in visual function are present in patients. The anatomical remodeling observed in RBCs during photoreceptor degeneration seems to represent an adaptive response to altered synaptic input that allows physiological function to remain preserved despite progressive loss of photoreceptor input. Whether these differences also hold true for other retinal and neuronal circuits is unknown, but our findings highlight the ability of neuronal dendrites to respond to changes in input. Discovering the mechanisms underlying dendritic and synaptic plasticity in RBCs may further elucidate the ability of other neurons in the CNS to adapt to their altered inputs.

## Materials & Methods

### Animals and animal care statement

This study was carried out in accordance with the recommendations in the Guide for the Care and Use of Laboratory Animals of the National Institutes of Health, and the Association for Research in Vision and Ophthalmology Statement for the Use of Animals in Ophthalmic and Vision Research. The animal use protocol for retinal cells was approved by the University of California, Los Angeles Animal Research Committee (Protocol 14-005). Male and female mice were used in approximately equal numbers. Transgenic P23H mice on a pure C57BL/6J (B6J) background were originally developed by the Palczewski Lab and were purchased from The Jackson Laboratory.

### Solutions

After dissection, retinal tissue was maintained in Ames medium (pH 7.4, 283 mOsm) buffered with bicarbonate (Ames-bicarb) and equilibrated with 95% O_2_/5% CO_2_). When slicing with the vibratome, the dissected tissue was maintained in Ames medium (pH 7.4, 283 mOsm) buffered with HEPES (Ames-HEPES) and bubbled with 100% O_2_. The standard internal solution for whole-cell patch-clamp recordings consisted of (in mM): 125 K^+^-aspartate, 10 KCl, 10 HEPES, 5 N-methyl-D-glucamine-HEDTA, 0.5 CaCl_2_, 0.5 MgCl_2_, 0.1 ATP-Mg, 0.5 GTP-Tris, 2.5 NADPH (pH 7.3, 280 mOsm). For all experiments, Neurobiotin (Vector Laboratories) was dissolved in the internal solution at 0.5% (5 mg per ml) with 100 μM Alexa Fluor 647 hydrazide.

### Preparation of retinal slices

Prior to each experiment, animals were dark adapted for >6 hours, but typically overnight. The retinal dissection and preparation of retinal slices were performed under infrared illumination. Animals were euthanized by cervical dislocation, and the dorsal aspect of each eye was marked prior to enucleation. After enucleation, the eyecups were moved to an Ames-bicarb heated to 32°C. Each eyecup was bisected into dorsal and ventral halves; the ventral half was discarded. From the dorsal half, a rectangular section of retina was cut and then separated carefully from the retinal pigment epithelium. The isolated section of retina was embedded in 3% low-temperature-gelling agar dissolved in Ames-HEPES solution. The retina was sliced in cold Ames-HEPES with a vibratome to obtain 200 μm-thick slices. Slices were made perpendicular to the retina to obtain a cross-section of retinal tissue with intact retinal circuitry. The retinal slice selected for recording was mounted on a recording dish; the slice was held in place by a custom-made anchor and moved to the microscope where it was superfused with Ames-bicarb solution kept between 32-35°C. The remaining retinal tissue was stored in a light-tight container with bubbled Ames-bicarb solution and kept at 32°C. Any remaining retinal slices were stored in a light-tight container with bubbled Ames-HEPES solution and kept at room temperature.

### Identifying rod bipolar cells

Bipolar cells can be identified from the size and position of their cell bodies (*32*, *34*). RBCs are anatomically defined by their numerous branches moving up the OPL, their cell body that pushes towards the top of the INL, and their long axon that stretches towards the bottom of the IPL with large, distinct bulbar axon terminals. To document the morphology of the cells while recording, 100 μM of the dye Alexa Fluor 647 hydrazide (Thermo Fisher Scientific) was added to the pipette internal solution. The retinal slice was then viewed *in situ* with a Prime BSI Express camera (Teledyne Photometrics), mounted on a Scientifica SliceScope 1000 equipped with an Olympus 40x water immersion objective. The cell was imaged, first in near infrared and then with a cy5.5 filter set (epifluorescence) and a CoolLed pE-4000 light source. The images were analyzed with MicroManager and further processed with ImageJ.

### Whole-cell patch-clamp recordings

Whole-cell patch-clamp recordings were performed with a Multiclamp 700B (Molecular Devices) patch-clamp amplifier. We used borosilicate glass micropipettes (18-22 MOhm) filled with the KAsp internal solution. After breaking into the cell, recordings were made in voltage-clamp mode with V_m_ = -60 mV. Light stimuli (10ms) were delivered from a monochromatic 405-nm LED, calibrated as in previous studies (*34*). Electrophysiology data were filtered at 80 Hz, sampled at 10kHz, and acquired with Symphony (https://open-ephys.org/symphony/), an open-source MATLAB-based data-acquisition system.

### Response-Intensity relationships

To calculate the normalized amplitude of the light response to a given stimulus intensity, we correlated each response with a template generated from the average response across all flash intensities. We then measured the response amplitude relative to a baseline measured in the 200 ms interval before flash delivery. The amplitudes were scaled by the maximal response to the brightest flashes. This template-scaling procedure produced consistent estimates of the more variable dim-flash responses than measuring peak current deflections (*34*). We fit the relationship between light intensity (Φ) and response amplitude with the Hill equation,

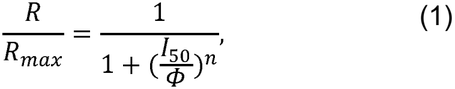

where *R* is the response in pA, *R_max_* is the maximum or saturating value of *R* to bright flashes, *I_50_* is the value of the stimulus intensity producing a half-maximal response, and *n* is the Hill coefficient. The responses in Fig. 5 were fit with a two-component saturating exponential,

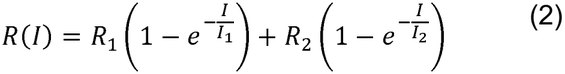

where R₁ and R₂ (pA) are the maximal amplitudes of the high and low sensitivity components and I₁ and I₂ (photons µm⁻²) are the flash strengths at which each component reaches 63% of its maximum.

### Immunohistochemistry and Imaging

Following electrophysiological recordings, the entire retinal slice was fixed in 4% paraformaldehyde in PBS (phosphate-buffered saline) and incubated in a blocking solution containing 5% normal donkey serum and 0.05% Triton X-100 in 1x PBS. Neurobiotin, which had been introduced during whole-cell recordings, was visualized by treatment with Alexa Fluor 647 conjugated streptavidin (1:100; Thermo Fisher Scientific). All slices were subsequently labeled with Alexa Fluor 488 conjugated peanut agglutinin (PNA; 1:100; Thermo Fisher Scientific). Slices were additionally immunolabeled with antibodies to either C-terminal binding protein 2 (CtBP2; 1:100; BD Biosciences) or protein kinase C alpha (PKCα; 1:100; Invitrogen). Primary antibodies were detected with Alexa Fluor 568 conjugated secondary antibodies raised against mouse (1:200; Thermo Fisher Scientific) or rabbit (1:200; Thermo Fisher Scientific).

Imaging was performed with a Leica Stellaris confocal microscope equipped with a 63x oil-immersion objective. Z-stacks were acquired at 0.3-µm intervals. To improve resolution of fine dendritic processes, all z-stacks were processed with LIGHTNING deconvolution and computational image-processing software in the Leica LAS X program. Maximum-intensity projection images were generated with the Leica LAS X program. We generated three-dimensional reconstructions of recorded cells using Imaris software and visualized them in Blend mode, where we obtained volumetric measurements of the soma and dendritic arbor by surface reconstruction. Soma diameter was measured as the full width of the soma in maximum-intensity projection images. We reconstructed dendritic morphology using the Imaris Filament Tracer module, from which total dendritic length, branch point number, and terminal point number were quantified.

### Quantification and statistical analysis

After initial data collection in MATLAB or Imaris, all data were analyzed with custom scripts written in R. All averages are reported as mean ± standard error of the mean. We used Shapiro-Wilk’s test for normality. Comparisons among groups were performed with Welch’s one-way analysis of variance (ANOVA), followed by a Games-Howell *post hoc* test. A p-value of less than 0.05 was considered significant.

## Commercial Relationships

none.

