## Supplementary figures and images for "Dendritic plasticity of rod bipolar cells during retinal degeneration"

### Supplemental Fig 1

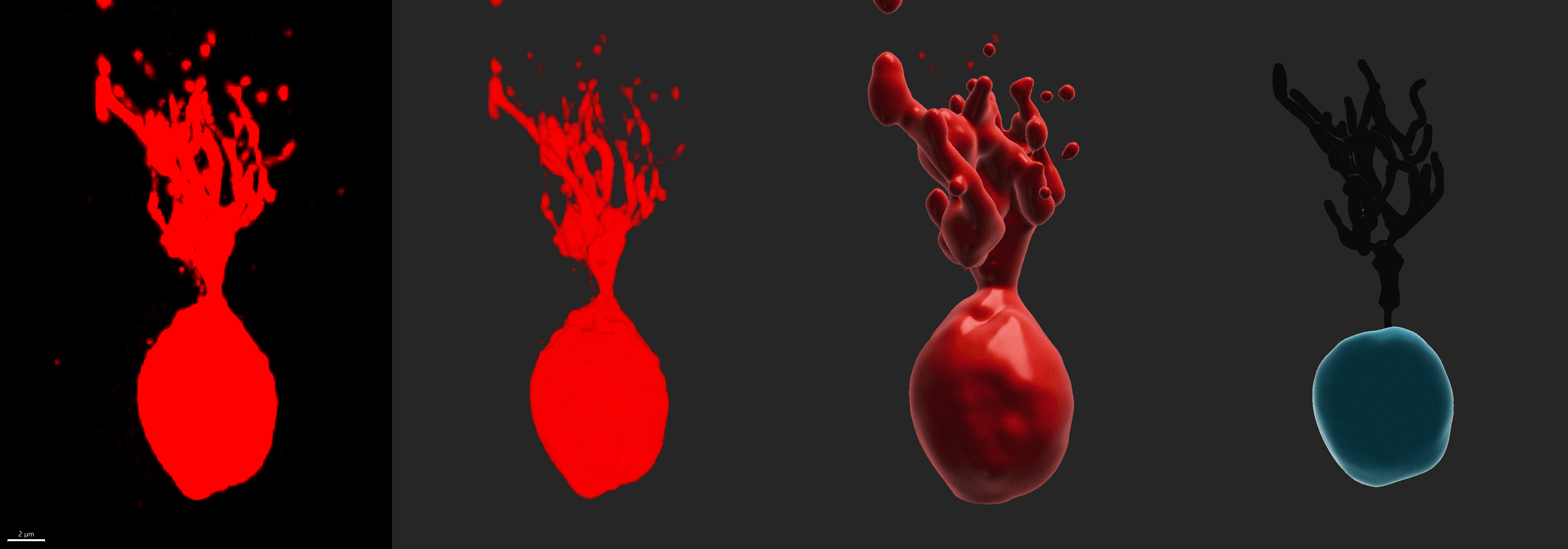
